# PRIoriT: Revealing the Origins of Transfer Across the Prokaryotic Tree of Life

**DOI:** 10.64898/2026.12.17.774924

**Authors:** Ori Ben-Shir, David Burstein

**Affiliations:** The Shmunis School of Biomedicine and Cancer Research, Tel Aviv University

## Abstract

Horizontal gene transfer (HGT) is a key driver of the rising rates of antibiotic resistance, a significant threat to human health. One of the main modes of HGT is plasmid conjugation. To initiate conjugation, the relaxase protein binds to the origin of transfer (*oriT*), the only DNA element required in *cis* by the plasmid. Immediately downstream of the *oriT* lies the leading region, which has recently been shown to harbor diverse anti-defense islands, vital in the plasmid evasion of bacterial immunity during conjugation. Despite its crucial role and location, the majority of plasmids, including those with well-annotated conjugation systems, lack any *oriT* annotations. Here, we introduce PRIoriT (<u>PR</u>edictive Identification of *<u>oriT</u>*), a framework combining classical machine learning with methods adapted from object detection that integrates genomic context, secondary structure, and local physicochemical attributes to accurately detect *oriT* sites across the prokaryotic tree of life. We evaluated the model on external validation sets and in out-of-distribution settings, testing its ability to detect *oriT*s that vary from the training set in the sequence, host taxonomic order, and even mobility group, achieving high predictive accuracy. Characterization of plasmid mobility in the IMG/PR database using PRIoriT resulted in a ten-fold increase in annotated *oriT*s, spanning diverse ecosystems, mobility groups, and host phylogenies, including hosts from 23 distinct phyla lacking any prior *oriT* annotations in this database. This expansion uncovers the mobilization strategy for numerous plasmids, vastly increasing the set of known hijacker plasmids, and reveals multiple putative novel relaxases. By mapping horizontal gene transfer within the mobilome, our findings could improve the prediction and surveillance of antibiotic resistance spread, while the extended dataset of *oriT*s enables the discovery of novel anti-defense genes in the leading region, providing avenues for microbiome intervention.

## Introduction

Plasmids are major vectors of DNA mobilization between bacterial hosts (Smillie et al. 2010), enabling the dissemination of genetic content within microbial communities. This cargo often encodes beneficial genes for their host, including virulence and antibiotic resistance (Carattoli 2013), metabolic functions (Saati-Santamaría 2023), and environmental resistance (Pöntinen et al. 2017). Consequently, they present a significant threat to public health through the spread of antibiotic resistance genes (Murray et al. 2022). While plasmids may carry genes beneficial for their hosts, they also impose a significant burden (Bethke et al. 2022). The delicate balance in the symbiotic relationship between the plasmid and its host has led to an arms race between bacterial defense systems and the plasmid’s evasion capabilities (Samuel et al. 2024; Garcillán-Barcia et al. 2025).

Among the diverse mechanisms of horizontal gene transfer (HGT), conjugation stands out as the most prevalent mode of plasmid mobility (Garcillán-Barcia et al. 2009). The conjugation initiates at the origin of transfer (*oriT*), where a protein complex termed the relaxosome nicks the plasmid DNA and binds to the nicked strand. The resulting nucleoprotein complex is then guided by the type IV coupling protein (T4CP) to the transport channel, known as the type IV secretion system (T4SS), which serves as the export mechanism between donor and recipient bacterial cells (Smillie et al. 2010). The *oriT* is the only DNA locus strictly required *in cis* for conjugation (Ares-Arroyo et al. 2024), and it defines the leading region, namely the first DNA region to enter the recipient bacterium, which has recently been shown to harbor anti-defense islands (Samuel et al. 2024).

The *oriT* is a non-coding element typically residing in the intergenic region of a plasmid. Unlike protein-coding open reading frames (ORFs), non-coding elements such as the *oriT* are typically smaller (often under 30 bp), lack well-defined boundaries (Ares-Arroyo et al. 2024), and are relatively tolerant to point mutations (Gottesman 2005), resulting in lower sequence conservation. Thus, traditional computational identification methods that rely on sequence similarity, such as oriTfinder (X. Li et al. 2018), often struggle to detect all *oriT*s in understudied bacteria. The limited ability to annotate *oriT* loci is strikingly evident in the IMG/PR plasmids database (Camargo et al. 2024), representing a large diversity of plasmids from both isolates and metagenomic samples. In this comprehensive database, only 5.8% of the plasmids (41,195 out of 699,973) have *oriT* annotations. The gap is particularly conspicuous among plasmids containing the relaxase gene, which, presumably, should contain *oriT* sites, yet only 6.7% (27,561 out of 411,159 relaxase-bearing plasmids) have such an annotation. Recent studies used *oriT* colocalization with the relaxase in a non-coding region to uncover novel *oriT* families (Ares-Arroyo et al. 2024, 2026). However, this approach focused on Gammaproteobacteria and relied on the existence of a known relaxase. To overcome these limitations, we adapted strategies successfully used for other non-coding elements, such as origins of replication and promoters, by integrating genomic context (Y. Li and Gao 2025) and DNA physicochemical properties (H. Lin et al. 2014).

We developed PRIoriT (<u>PR</u>edictive Identification of *<u>oriT</u>*), a LightGBM-based classifier, trained on the IMG/PR database. Our model integrates various features: the genomic context of the *oriT*, its secondary structure, local physicochemical properties of the DNA, and plasmid-wide attributes. We demonstrated the model’s capabilities by evaluating its ability to generalize to unseen data across multiple scenarios and on external benchmarks, where it outperformed the current gold-standard tools. Applying our model to IMG/PR yielded a 10-fold increase in identified *oriT* sites, including in bacterial hosts with no previously known *oriT* sites, effectively expanding the known host range available via conjugation. We concluded by leveraging predicted *oriT* neighborhoods to identify putative novel relaxase families.

## Results

### PRIoriT is a gradient boosting framework for *oriT*s identification

Developing a machine-learning framework for *oriT* detection requires addressing three specific ambiguity challenges: target resolution, boundary definition, and directionality. First, target resolution concerns whether the model will identify the *oriT* region in its entirety or specifically its *nic* site. Second, the lack of clearly defined boundaries of the *oriT* further complicates the task, as the span of *oriT*s varies significantly across resources (Ares-Arroyo et al. 2024), ranging from 19 to 701 bp. Finally, despite being a double-stranded segment, the *oriT* region exhibits directionality, defined by the nicked strand and the leading region entering the recipient cell first. With these considerations in mind, we developed PRIoriT (<u>PR</u>edictive Identification of *<u>oriT</u>*). We defined the sampled input as a 200-bp DNA sequence and evaluated both strands of the plasmid to capture directionality, labeling only the strand containing the *nic* site itself as positive. To bridge the gap between classifying 200 bp subsequences and detecting the specific *oriT* region within a plasmid, a sliding-window approach was employed, resulting in partially overlapping subsequences. It is worth noting that such a setup yields non-independent samples with skewed score probabilities. To overcome this issue, we developed a second phase that applies non-maximum suppression (NMS), a method commonly used in computer vision for object detection (Neubeck and Van Gool 2006). Relying on this design, PRIoriT implemented two distinct tasks: identifying the *oriT* location and determining its strand orientation.

### PRIoriT generalized beyond homology, mobility groups, and host taxonomy

We conducted an initial evaluation of PRIoriT on a high-confidence test set of 929 plasmids from IMG/PR, each containing a single detectable *oriT* with a known *nic* site (see Methods). Since *oriT* loci are inherently scarce, the resulting dataset is highly imbalanced, with only 0.375% positive samples, and we therefore report metrics strongly geared toward minority detection. Specifically, here we report precision-recall curves and average precision to assess overall performance, alongside the F1 score at a threshold optimized on the validation set. Establishing our baseline scenario, on the complete held-out test set, PRIoriT achieved an average precision of 0.96 (Figure 2) and an F1 of 0.94 in detecting both the *oriT* location and its strand orientation.

**Figure 1:**
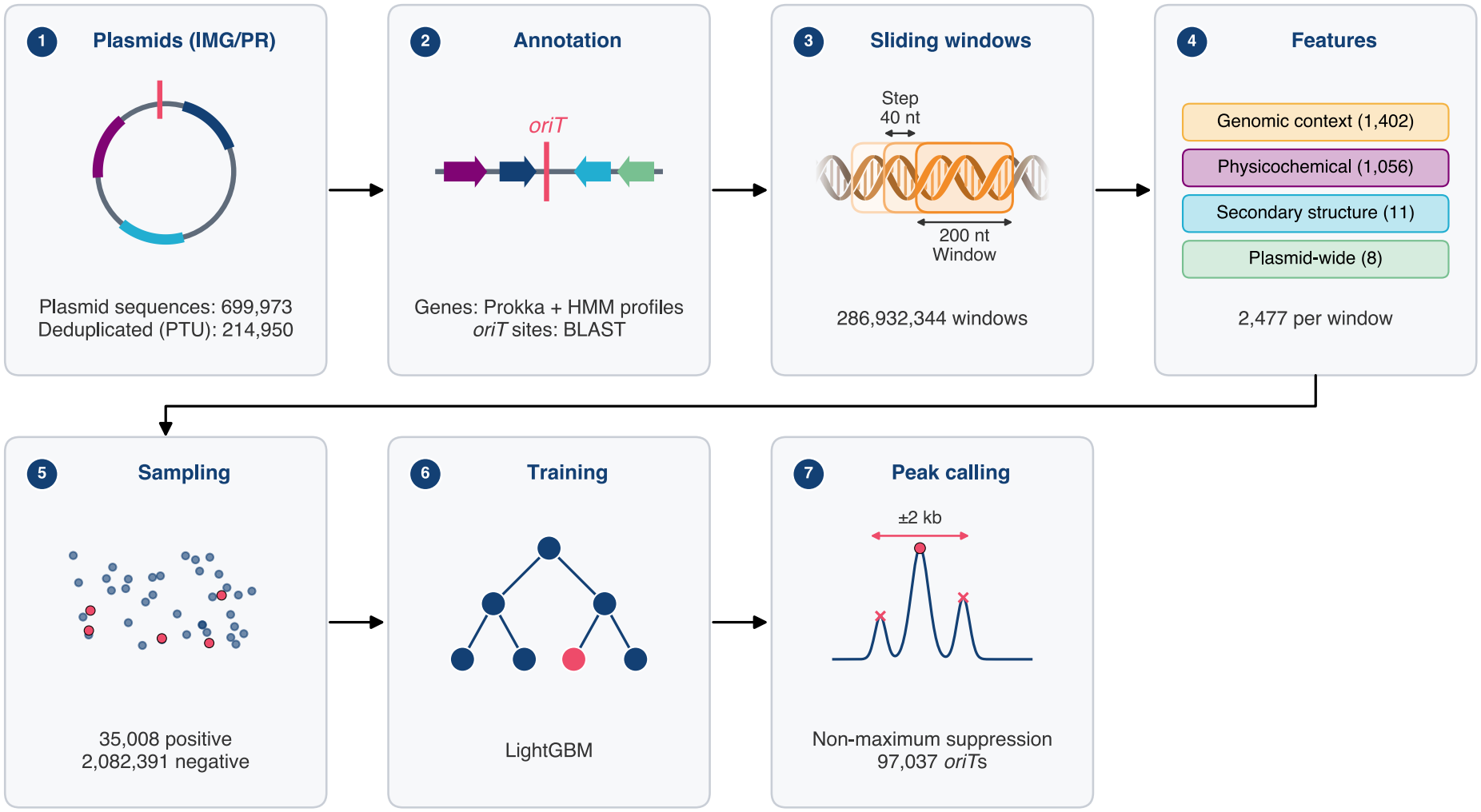
PRIoriT Overview. Overview of the main stages of the PRIoriT framework (see Methods for details). The plasmids used in this study were curated from the highly diverse IMG/PR database (Camargo et al. 2024), consisting of both isolates and metagenomic samples. We reduced biases by employing a deduplication procedure based on the Plasmid Taxonomic Unit (PTU) (Redondo-Salvo et al. 2020), yielding 211,791 plasmid sequences. To create the positive training set, we identified 10,049 *oriT* regions via a BLAST search against a curated dataset of known *oriT* sequences from multiple sources (X. Li et al. 2018; Zrimec 2020; Ares-Arroyo et al. 2023). After partitioning the plasmids into training (75%), validation (5%), and test (20%) groups to ensure a representative evaluation, we addressed the dataset scale by employing an aggressive sampling strategy, which produced a training subset of ∼2.1 million loci that incorporates complete plasmid sequences with a diverse set of samples from a wide variety of plasmids. To effectively classify these loci, we engineered a set of 2,477 features (Table S2) that can be categorized into four groups, representing the following: (i) the genomic context of the *oriT*; (ii) the region’s secondary structure, as the *oriT* region was reported to include inverted repeats resulting in hairpins; (iii) the physicochemical properties of the DNA at the *oriT* region; and (iv) plasmid-wide attributes, such as sequence length, GC content, and the presence of a relaxase gene in the sequence. These features served as input to PRIoriT, a LightGBM classifier for *oriT* detection, optimized through a rigorous machine learning pipeline optimization process (see Methods).

**Figure 2:**
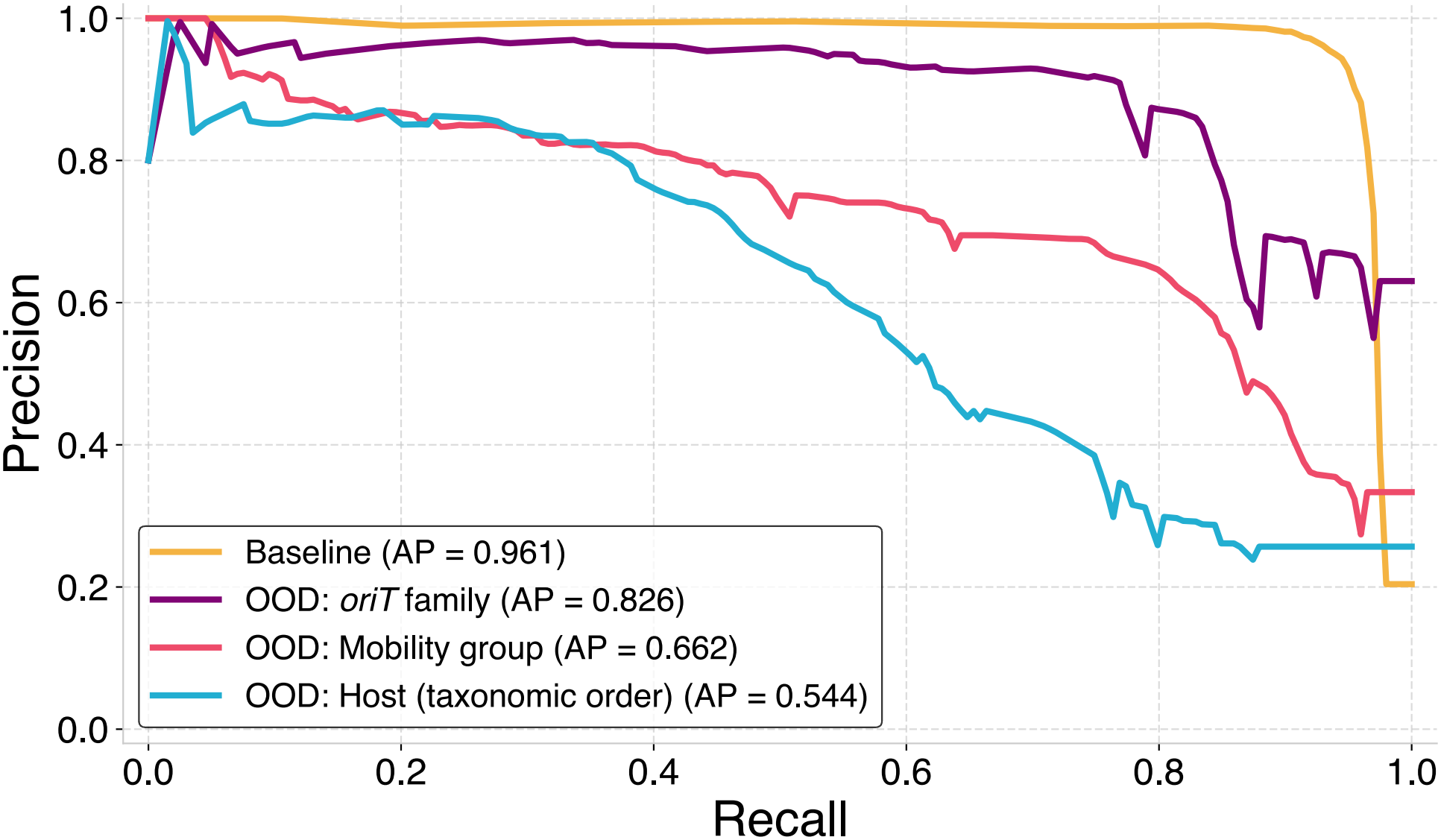
Performance assessment for *oriT* detection. Comparing precision-recall performance of generalization to out-of-distribution (OOD) data with the model’s baseline *oriT* detection capabilities (including both the location and strand orientation). All scenarios under the same criterion are macro-averaged. In our first task, assessing the ability to identify *oriT* sequences that the model was not trained on, we clustered known *oriT* sites to generate distinct holdout sets. We examined the model on five distinct clusters containing well-known *oriTs* from the following plasmids: ColE1, RK2, pMV158, R751, and pSC101 (Figure 3b, 3e). PRIoriT achieved F_1_ scores above 0.83 in all but the latter.

**Figure 3:**
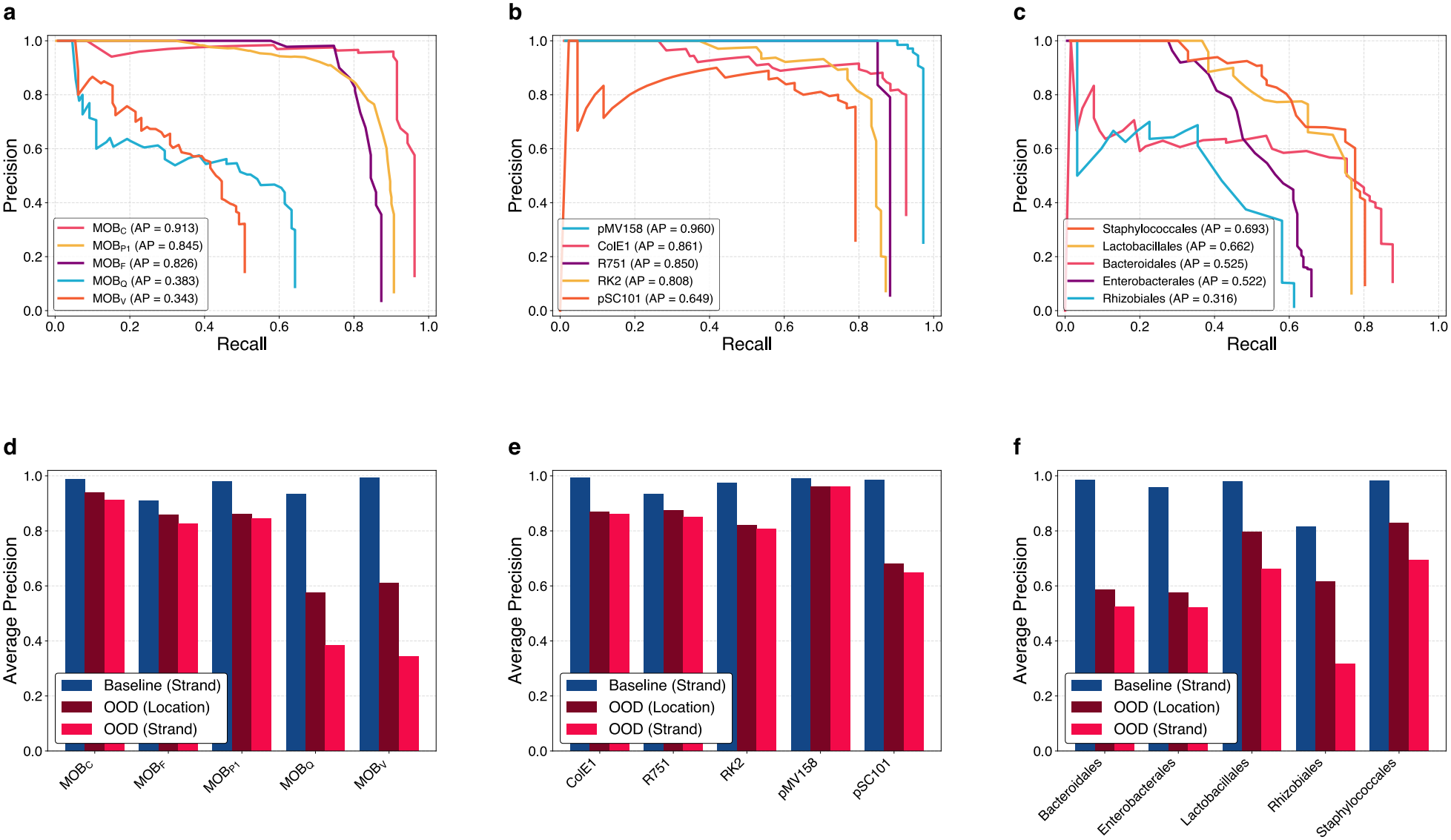
Performance of out-of-distribution (OOD) detection of *oriT*. **a–c.** Detailed Recall-Precision curves for the different OOD prediction scenarios. **d–f.** Comparison of the baseline model’s Average Precision (AP) with the model’s OOD variations on the same plasmid groups.

A central challenge we aimed to address is PRIoriT’s capacity to identify novel *oriT*s in unseen biological contexts. This is especially important given the limited number of known *oriT* loci and the disparity in annotation coverage between annotation of relaxase genes and *oriT* sites. To investigate this, we designed an out-of-distribution (OOD) evaluation framework, systematically partitioning the data into training and holdout test sets based on three distinct biological criteria. Each criterion demonstrates a different aspect of generalization. First, holding out by *oriT* sequence similarity ensured the model learned deeper structural and physicochemical signatures, rather than relying on simple sequence homology. Second, partitioning by mobility (MOB) groups tested whether detection remains robust across highly divergent plasmid backbones and transfer machineries. Finally, excluding specific host taxonomies at the order level probed how well the model handles distinct cellular environments, characterized by shifts in global nucleotide usage and host-specific genomic adaptations. By iteratively retraining the model while excluding these specific groups, we ensured that PRIoriT can reliably extrapolate beyond its training space. Because OOD detection shifts the output probabilities yielded by the model, we mitigated the resulting miscalibration with a task-specific threshold optimized on the validation set (see Methods).

We next evaluated generalization across diverse transfer machineries by partitioning the plasmids according to their mobility groups. Detecting *oriT* location, PRIoriT maintained F1 scores above 0.82 for MOBP1, MOBF, and MOBC, with lower performance in MOBV (0.68) and MOBQ (0.64) (Figure 3a, 3d). The latter two also showed an uncharacteristically large performance drop in detecting the *oriT* strand orientation (MOBV = 0.47; MOBQ = 0.5). Notably, this performance is not reflected in our baseline scenario, which achieved an F1 score of 0.99 for MOBV and 0.93 for MOBQ on the same plasmids, indicating that the detection of MOB groups unrepresented in the training set is the culprit, rather than a general weakness of the model under these mobility groups. Since these groups are phylogenetically closer to MOBP than to MOBF (Coluzzi et al. 2022), we hypothesize that this stems from the mechanism of action of MOBQ and MOBV relaxosomes, which are less complex and operate on smaller *oriT*s (Smillie et al. 2010). As a result, *oriT* sites in these groups likely possess simpler (i.e., less distinctive) structural signatures that are inherently harder for the model to capture.

To test the ability of PRIoriT to detect *oriT* sites across large taxonomic distances, we evaluated generalization across five prevalent bacterial orders: Enterobacterales, Staphylococcales, Bacteroidales, Lactobacillales, and Rhizobiales (Figure 3c, 3f). Each order was sequentially excluded from the training set, thus evaluating our ability to detect *oriT*s from these unseen orders. Despite the known existence of broad host range plasmids, F1 scores were lower and more variable compared to other criteria. While Staphylococcales and Lactobacillales maintained relatively stable scores (F1 > 0.74), recall dropped for Enterobacterales, Bacteroidales, and Rhizobiales.

As a result of these evaluations, we decided to employ three modes of operation to PRIoriT, providing different levels of guarantees and geared toward different workflows. First, annotation mode, designed to provide reliable *oriT* annotations, corresponds to a precision of 0.95 on in-distribution data. Second, expansion mode, aimed at safely expanding on known *oriT* annotations, keeps precision relatively high at 0.88 on in-distribution data. The third and final mode, exploration mode, is intended to detect novel *oriT*s and achieves a precision of 0.75 on in-distribution data. It can be used to identify candidates for experimental validation or for exploratory research on large-scale datasets, where a small portion of false positives are tolerable. While PRIoriT can identify both the *oriT* location and its strand orientation, we turned off the latter in exploration mode, as our evaluations showed strand-orientation identification is not sufficiently accurate on OOD data, where it is designed to be used.

### PRIoriT outperformed gold-standard *oriT* detection tool

We benchmarked PRIoriT against the current gold-standard tool for *oriT* detection, oriTfinder, using its native evaluation dataset. The dataset contains 43 mobilizable plasmids and an additional 50 plasmids that are putatively non-mobilizable, lacking annotations for relaxase, T4CP, and T4SS genes. As these mobilizable plasmids lack an experimentally characterized *oriT* site, locus-level accuracy cannot be assessed for either tool; instead, we evaluate the ability to accurately predict plasmid mobilization status. PRIoriT matched oriTfinder’s perfect specificity and positive predictive value, while improving sensitivity from 88.4% to 100%.

### PRIoriT generalizes to an experimentally validated dataset

We further verified PRIoriT against an empirically validated external dataset of 31 *oriT* sites across 30 plasmids with experimentally validated *nic* sites curated from oriTDB (G. Liu et al. 2025). To ensure our performance metrics were not inflated by sequence homology between these *oriT*s and the training data, we retrained the model on a dataset excluding homologous *oriTs* (see Methods). Under these constraints, PRIoriT generated 30 predictions, 25 of which correctly identified both the *oriT* location and its strand orientation, yielding a precision of 0.83 and a recall of 0.81. Finally, we investigated the six *oriT* sites that eluded detection. In three cases, the correct *oriT* was the model’s top-ranked prediction but was omitted from the final results because it was below the required confidence threshold, while in the other three cases, the model missed the correct *oriT* entirely. We also note that in several of the false positives, we identified a nearby secondary relaxase, which might indicate these are true *oriT*s that have not yet been characterized.

Finally, we evaluated PRIoriT capacity to detect novel *oriTs* reported in a recent study by Ares-Arroyo et al. (2024), which identified previously uncharacterized *oriT* families in Gammaproteobacteria. We deliberately omitted these *oriT* families from our training data and evaluated PRIoriT on five of these families that had experimentally validated and annotated *nic* sites. We identified 75 *oriT* sites from these five families in our IMG/PR test set. PRIoriT identified the correct location for 54 (72%) of these sites, achieving an F_1_ of 0.744 (precision = 0.707; recall = 0.784). These results were in line with the OOD evaluation of the more diverged *oriT*_pSC101_ family (F_1_ = 0.714) and demonstrate the ability of our approach to detect genuinely novel *oriT* loci.

### An order of magnitude expansion of predicted *oriT*s broadens taxonomic scope for conjugation

We analyzed all 211,791 PTUs in the IMG/PR database using PRIoriT’s exploration mode (75% expected precision) to characterize plasmid mobility in nature across a diverse set of environments. The model predicted 97,037 *oriT* loci, resulting in a more than 10-fold increase in the number of plasmids with annotated *oriT,* from 7,378 (3.43%) to 81,799 (38.05%) (Figure 4a). Additionally, this increased sensitivity was achieved while recalling more than 90% of the previously annotated *oriTs*. We detected *oriT* loci in plasmids spanning a wide range of ecosystems, mobility groups, and host phylogenies, including both Gram-negative and Gram-positive bacteria as well as archaea (Figure 5). Of the 88,514 plasmids with annotated relaxases, we detected *oriT* loci in 47,823 (54.02%), of which the vast majority (94.28%) were newly identified (Figure 4a).

**Figure 4:**
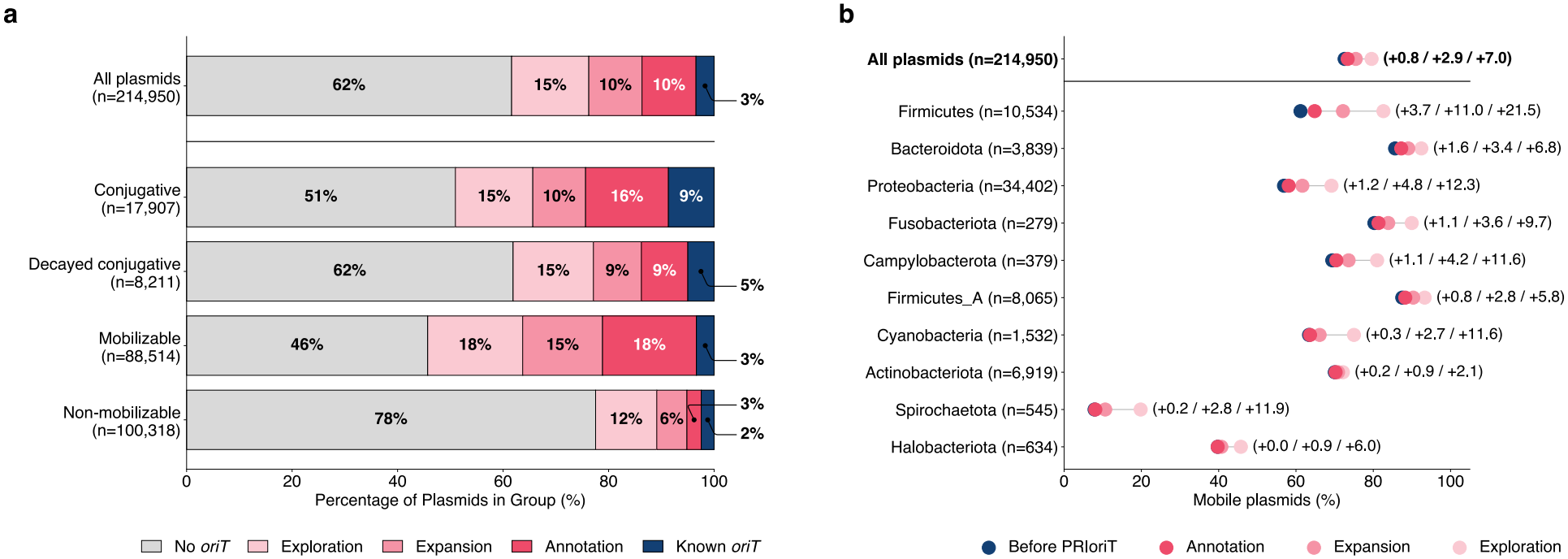
Detection of *oriT*s in IMG/PR. **a.** Proportion of plasmids with predicted *oriT* by PRIoriT mode and CONJScan mobility category. **b.** Impact of PRIoriT on plasmids with annotated mechanisms of transfer by phyla.

PRIoriT newly identified *oriT* loci, substantially expanded the annotated mechanism of transfer among IMG/PR plasmids. Specifically, we examined non-mobilizable plasmids with annotated *oriT*, known as pOriT (Ares-Arroyo et al. 2023). Such plasmids were shown to be capable of hijacking the conjugative system of colocalized plasmids (Chang and Cohen 1978). Across the 100,318 plasmid sequences classified as non-mobilizable by CONJScan, the number of sequences with annotated *oriT*, likely representing pOriT, increased from 2,446 (2.44%) to 22,536 (22.46%). Overall, incorporating these predictions increased the proportion of plasmids with annotated transfer mechanisms by 6.98%, from 72.59% (156,024 plasmids) to 79.57% (171,027 plasmids, Figure 4b).

Plasmid host range is a vital aspect in the research of antibiotic resistance dissemination and the development of tools for microbiome engineering. For this reason, we quantify how our model expands the range of bacterial hosts that previously lacked any plasmid with an *oriT* annotation. Among the plasmids in IMG/PR with assigned hosts for which PRIoriT predicted an *oriT* locus, we identified 4,317 different bacterial species without any prior plasmid in the database with an *oriT* annotation. This trend of widespread host distribution of previously uncharacterized *oriT* loci continues across diverse orders and classes, and remarkably also 23 distinct phyla, including some archaeal phyla, with their first recognized *oriT* (Figure 5).

**Figure 5:**
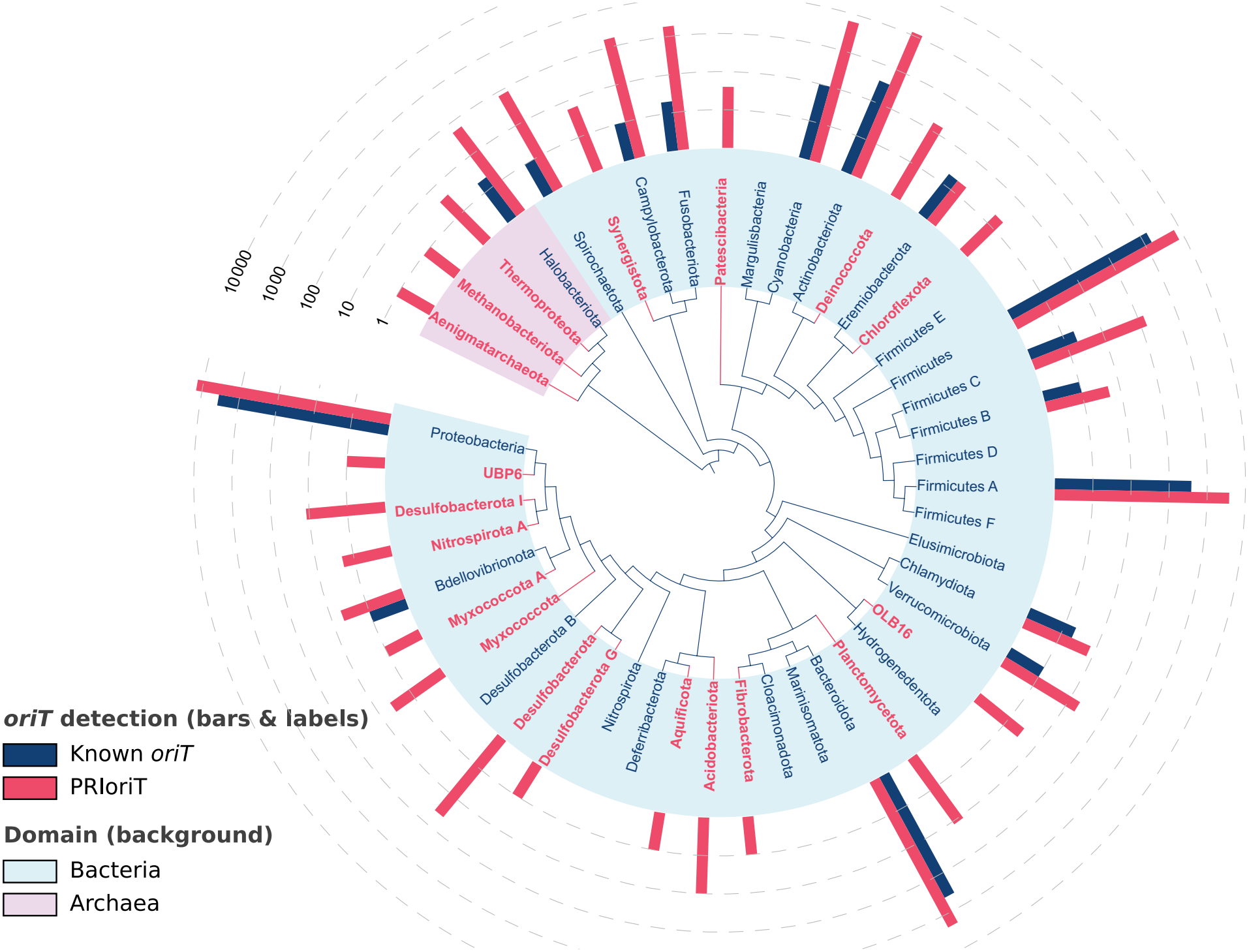
Detection of *oriT* in new phyla in the IMG/PR database. Phylogeny presenting *oriT* detections at the phylum level of the plasmid hosts. Phyla without any known prior *oriT* within IMG/PR are colored in pink. The outer ring shows the number of detected *oriT*s in the phyla on a log_10_ scale. Previously annotated *oriT*s are in blue; newly predicted *oriT*s are in rose.

### Predicted *oriT*s neighborhood analysis identifies novel relaxase families

The *oriT* sites are typically located adjacent to relaxase genes, a feature commonly used to aid their identification. However, this approach is inherently constrained by our current knowledge of relaxase families. We sought to leverage the newly detected *oriT* sites to reverse this approach and identify novel relaxase families, and potentially new mobility groups. To do so, we focused on candidate protein clusters that were consistently located adjacent to predicted *oriT* sites, had no known function, and whose average size roughly matched known relaxase sizes. For each cluster, we computed the structure of its representative using ESMFold (Z. Lin et al. 2023) and searched against a curated database of relaxases using Foldseek (van Kempen et al. 2024). We concluded by analyzing the evolutionary relationship between the candidate relaxase families, with prominent members of the matching mobility group relaxases.

Our analysis resulted in 2,526 clusters (34,240 proteins) of novel relaxase candidates, out of which 67 are structurally similar to known relaxases. Specifically, 48 clusters are structurally aligned with the relaxase domain itself, with the other 19 aligning to other domains such as the primase, nuclease, and helicase. Further classification of the 48 relaxase-aligned clusters (770 proteins) revealed that 17 (445 proteins) aligned with relaxases from MOB_Q_, 19 (217 proteins) with MOB_P_, 10 (98 proteins) aligned with relaxases from the MOB_V_ family, and another two (10 proteins) aligned with MOB_F_. Gold-standard relaxase annotation tools in combination with our own curated set of known relaxase HMM profiles failed to detect any member of 21 of these clusters (at any threshold), suggesting they may represent yet uncharacterized mobility groups. While these candidates showed a significant structural alignment (see, for example, Figure 6), their sequence identity was only 10% to 15% across the aligned regions. A phylogenetic analysis of these novel candidates alongside known relaxases demonstrates that the candidates form distinct, monophyletic clades (Figure 7).

**Figure 6:**
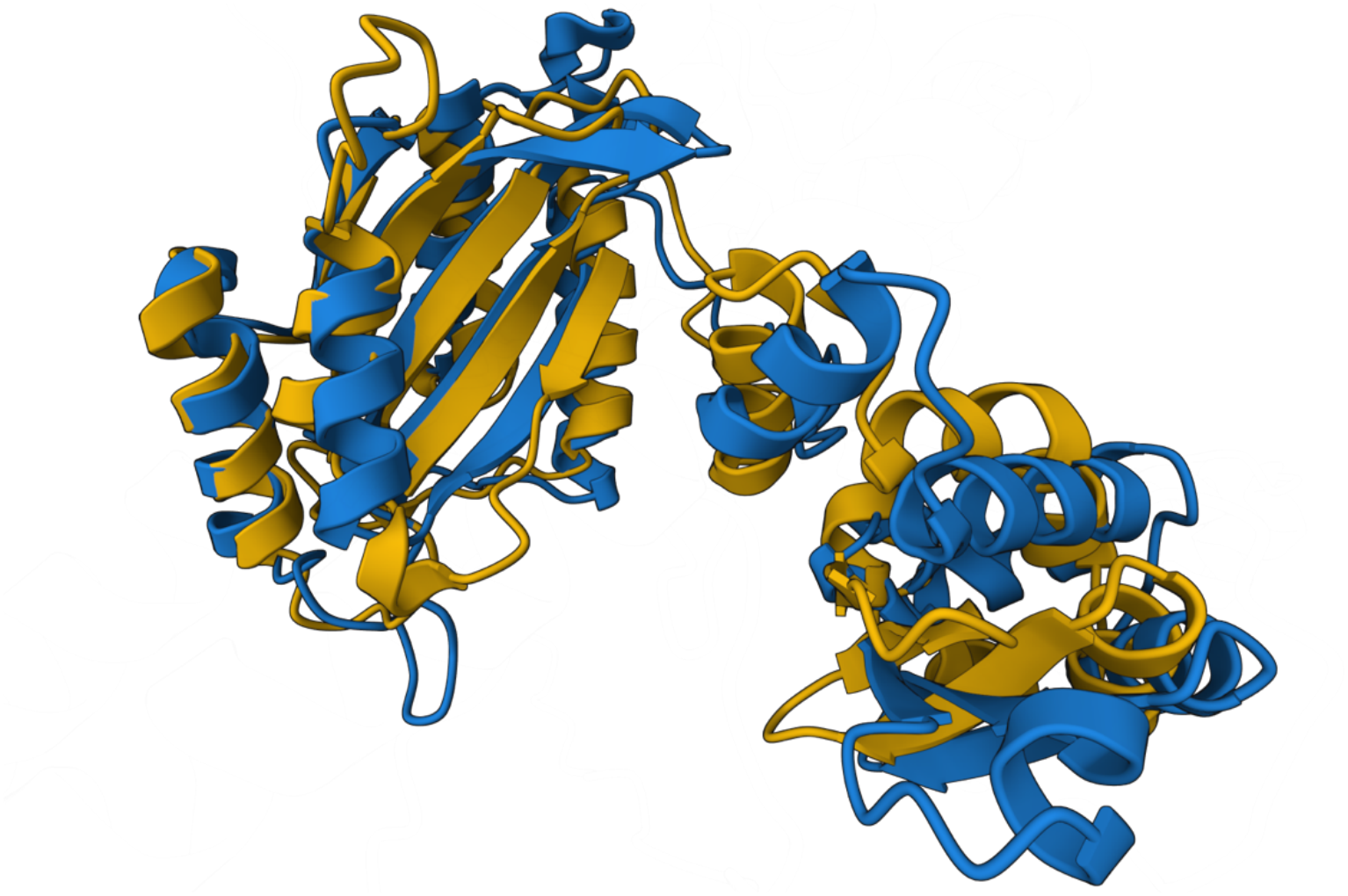
Example of a structural alignment of a putative relaxase family. The alignment of a newly predicted relaxase (‘AAAAHDOF_15’) found in the human gut (IMGPR_plasmid_3300029540_000029 Firmicutes_A phylum) with traI relaxase of MOB_P_ (UniProt ID: Q00191). The structural alignment was visualized with the NGL Viewer integrated into the Foldseek web server.

**Figure 7:**
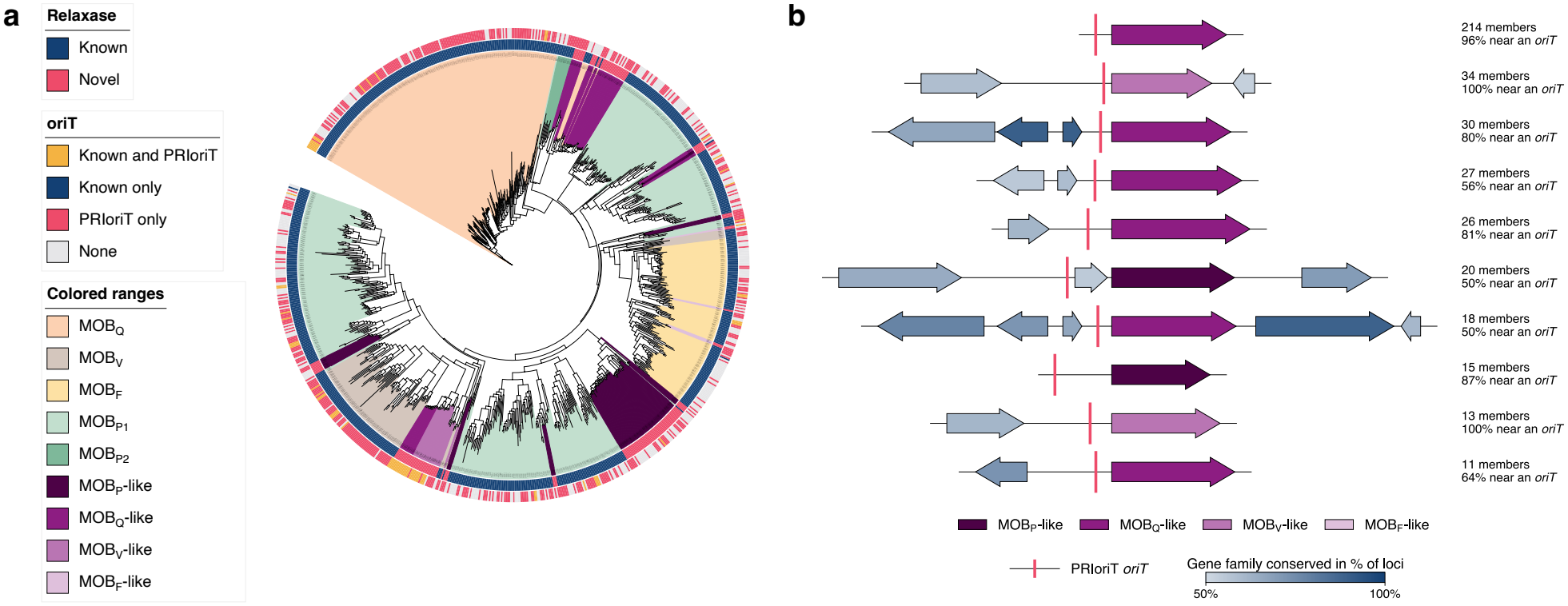
Phylogenetic tree of putative relaxase families. **a.** Phylogenetic tree of the relaxase domain from the 21 candidate families alongside 800 known representative relaxase domains from IMG/PR. **b.** Genomic context of ten newly detected families of putative relaxases, illustrating the synteny conservation across members of each cluster; the genes and the *oriT* are placed according to the median location among the group members; genes are shown up to a distance of ±4.5 kb from the relaxase.

**Figure 8:**
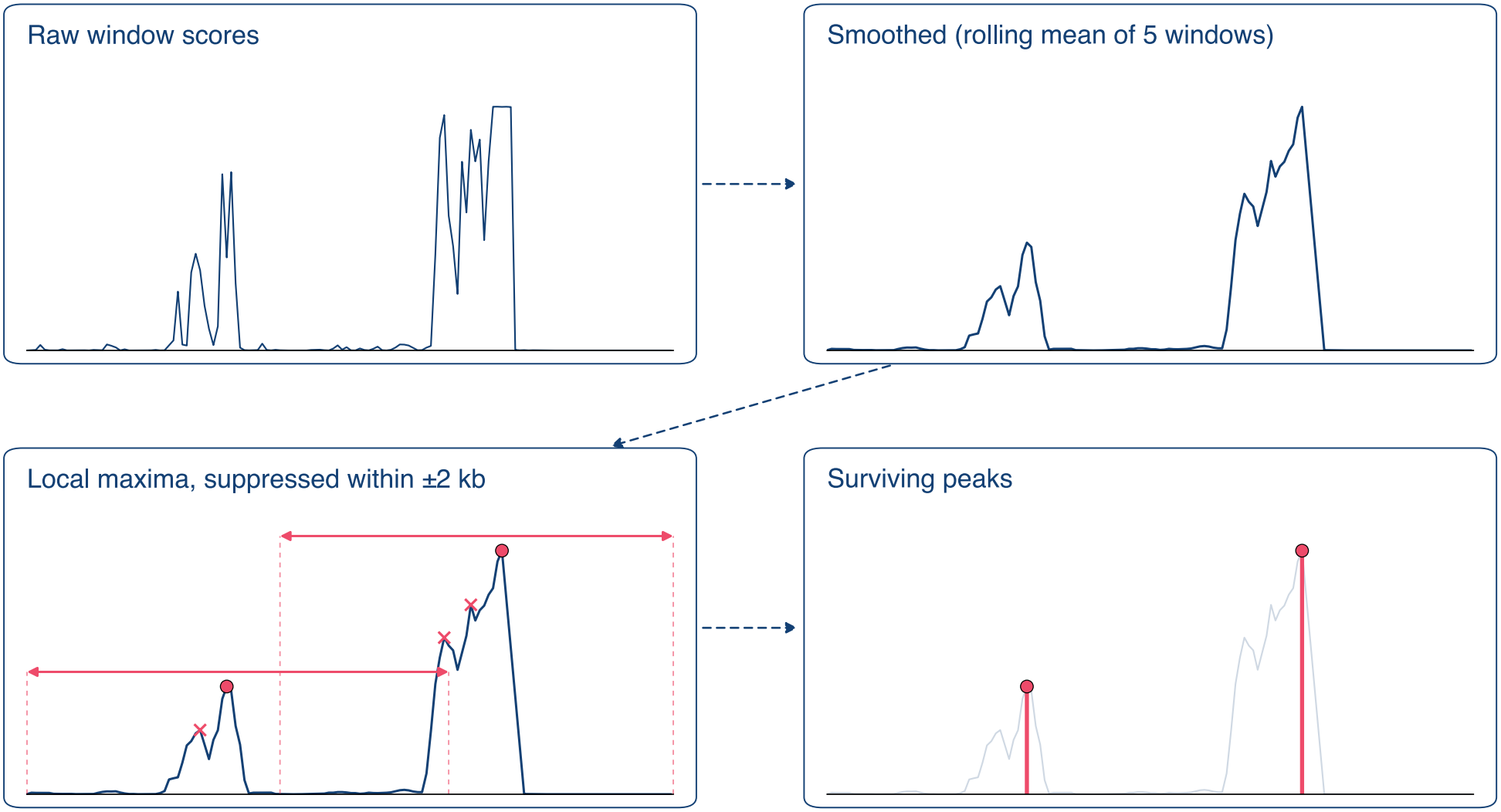
PRIoriT phase two (NMS). Illustrates PRIoriT phase two on the plasmid 3300047462_000127 from IMG/PR. Phase two includes three main steps: Smoothing the score with a rolling window, detecting local maxima, and greedily suppressing peaks within a 2 kb window.

## Discussion

The origin of transfer is the only element required *in cis* to enable plasmid mobilization (Ares-Arroyo et al. 2024), a key process behind the dissemination of antimicrobial resistance genes within microbial communities (Smillie et al. 2010). Evolutionary pressure favors the localization of key plasmid establishment genes near the *oriT* (Samuel et al. 2024). These genes, many of which encode anti-defense systems, are crucial for determining the plasmid’s host range and conjugation efficiency. Hence, the difficulty in reliably identifying *oriT* is a major bottleneck in deciphering the extent of horizontal gene transfer and hindering our ability to detect novel anti-defense systems. Current methods rely on a combination of sequence alignment and proximity to a relaxase gene (X. Li et al. 2018; Ares-Arroyo et al. 2024). These limit detection capabilities due to the low sequence conservation of non-coding elements and the existence of *oriT*s that are not adjacent to relaxase genes. In this work, we introduce PRIoriT, a machine learning algorithm that utilizes diverse biological signals, including physicochemical properties, DNA secondary structure, and genomic context, to identify novel *oriT* sites. Running PRIoriT on the IMG/PR database (Camargo et al. 2024) substantially increased the number of detected *oriT* sites across diverse taxonomic backgrounds.

We rigorously evaluated PRIoriT on various datasets. Because the model inherently yields lower confidence scores for *oriT*s different from those it was trained on, we implemented three operating modes geared toward different downstream workflows: annotation, expansion, and exploration modes. Notably, the exploration mode revealed that several apparent false positives in the external validation set might reflect incomplete ground-truth annotations rather than real errors. For example, PRIoriT predicted three distinct *oriT* sites on the pGO1 plasmid, which currently has only one annotated *oriT*. Remarkably, each predicted site co-localizes with a distinct relaxase gene, suggesting the model may have detected undiscovered functional sites or evolutionarily decayed *oriT*s.

With PRIoriT, we considerably expanded the catalog of available *oriTs* in the IMG/PR database. Although many exploratory predictions still require experimental validation, this catalog already broadens the range of bacterial hosts with annotated *oriT*s and uncovers numerous putative relaxase families. Notably, we found that many plasmids previously classified as non-mobilizable do harbor *oriT*s, and are thus capable of mobilization by co-resident conjugative plasmids. These findings support the high prevalence of such plasmids, termed pOriT, first demonstrated in *Escherichia coli* and *Staphylococcus aureus* (Ares-Arroyo et al. 2023). Our results further establish that pOriTs are widespread across phylogenetically distant bacterial hosts.

Despite its strengths, PRIoriT is subject to several limitations. First, while we have demonstrated robust generalization beyond the initial training distribution, the model’s current scope has been intentionally restricted to plasmid sequences. Consequently, its performance in *oriT* detection within ICEs, IMEs, and integrated elements in the chromosomes remains to be determined. Second, as a data-driven approach, PRIoriT’s capability is constrained by existing experimental data. Although it reliably identifies the general loci region, even for remote *oriT*s, it struggles to pinpoint the exact *nic* site or precisely define the region’s boundaries. Finally, historical misannotations of the nicked strand in public databases inevitably introduced noise into our training data, which affects the predictions. This issue arises partly because experimental conjugation assays validate overall *oriT* functionality, but most of these studies lack the resolution to identify the specific nicked strand and locus boundaries.

While the detection of *oriT* is a vital step, our data, alongside existing work, underscores the complex machinery and processes required for successful conjugation. Future effort is required to correlate *oriT* with the corresponding relaxosome and T4SS genes to map complete, functional conjugation systems. Additionally, preliminary analysis of the expanded *oriT* catalog points toward evolutionary pressure on the genomic organization around *oriT* and shows that the region is enriched for proteins with unknown functions, non-coding regions, and conserved gene orientations. Together, these features hint at intricate functional and regulatory regimes that remain undiscovered yet are likely essential for conjugation efficiency and plasmid establishment in the new host. Beyond opening new avenues for mechanistic study, PRIoriT’s greater sensitivity enables detection of mobilizable plasmids in a wide variety of bacterial hosts across taxonomic groups, including many with no known mobilizable plasmids to date, thereby contributing key information for the design of improved vectors for precise microbiome intervention.

## Methods

### Datasets compilation

The primary dataset analyzed in this study is based on all 699,973 plasmid sequences from the IMG/PR database as of August, 2023 (Camargo et al. 2024). Unless specified otherwise, we utilized a non-redundant subset of 214,950 sequences, selecting a single plasmid from each PTU. Within each PTU, we prioritized plasmids marked as putatively complete, isolate sources, longer sequences, and higher gene counts (in this order). We excluded 3,159 (1.46%) plasmids longer than 250 kb, resulting in a final dataset containing 211,791 plasmids. For the analysis of bacterial hosts without known mobilizable plasmids, we utilized the entire IMG/PR dataset, including multiple plasmids within the same PTUs. In addition, we manually compiled a dataset of 30 plasmids reported by oriTDB (G. Liu et al. 2025) to have an experimentally identified *oriT* and a known *nic* site, which we used as an external dataset to evaluate our model. Finally, we benchmarked the model against oriTfinder’s (X. Li et al. 2018) benchmark dataset, comprising 93 plasmids (43 annotated as transferable and 50 as non-mobilizable).

For each plasmid in our dataset, we compiled bacterial host, environmental biome, source (isolated organism, metagenomic sample, etc.), and plasmid completeness directly from the IMG/PR metadata. The plasmid mobilization status (conjugative, decayed conjugative, mobilizable, or non-mobilizable) was assigned computationally based on the conjugative machinery identified by CONJScan (Cury et al. 2020).

To identify bacterial taxa lacking any known *oriT*, we searched all plasmid sequences within IMG/PR with an annotated bacterial host. We marked a host taxonomy as having no previously known *oriT* only if none of its associated plasmid sequences had an annotated *oriT* within IMG/PR. In this analysis, we evaluated the complete IMG/PR database rather than the PTU-based deduplicated subset.

### Annotating known *oriT* sites

We compiled a dataset of known *oriT* sequences from multiple sources (G. Liu et al. 2025; Zrimec 2020; Ares-Arroyo et al. 2023). This unified dataset includes 484 unique *oriT* sequences, of which 126 were marked as experimentally verified in their respective sources, and 110 had additionally an experimentally verified *nic* site. These *oriT*s were used as queries in a blastn-short search (v2.17.0+, e-value=1e-04, dust=no) (Camacho et al. 2009) against our plasmid dataset. We excluded BLAST hits that did not intersect the query *nic* site or covered less than 20% of the query sequence. For overlapping hits, we prioritized those from experimentally verified *oriT* and with higher scores. Finally, we estimated the hits’ *nic* site coordinates from their alignments with the queries, which we then used as the definitive *oriT* locations for downstream training and analysis.

### Functional gene annotation

Gene calling and preliminary functional annotations of plasmid sequences were conducted using Prokka (v1.14.6.db1) (Seemann 2014) with the metagenome flag. For our machine learning training, we performed comprehensive functional annotation using the HMMER suite (v3.4) (Eddy 2011) hmmsearch (e-value ≤ 1e-08) against a collection of profile HMMs we curated. This collection encompassed functional annotations for KEGG orthologs (Kanehisa and Goto 2000), conjugative transfer systems (Robertson and Nash 2018; Garcillán-Barcia et al. 2020; Cury et al. 2020), biofilm formation genes, defense systems (Tesson et al. 2022), anti-defense systems (Tesson et al. 2025), and genes enriched within plasmid leading regions (Samuel et al. 2024).

For downstream post-analysis, we prioritized high-confidence annotations by dropping the HMM-based annotations (designed for high recall) and utilizing specialized annotation tools (designed for high precision). To this end, plasmid mobilization genes, as well as their conjugative systems, were classified using the CONJScan module of MacSyFinder (v2.0) (Cury et al. 2020; Néron et al. 2023).

### Compiling training and test sets for the classification model

The PRIoriT classifier operates on 200 nt sequence windows. To convert a plasmid sequence into model inputs, we employed a sliding-window approach with a 200 nt window and a 40 nt step size, resulting in partially overlapping windows. For each starting position, we generated two windows representing both strands, thereby enabling us to capture the orientation of the *nic* site, which was required for analyzing the plasmid leading region. Importantly, for training the classifier, we labeled a window as positive if and only if the *nic* site fell within the window coordinates on the corresponding examined strand. We labeled as negative windows on the complementary strand at the *oriT* locus, as well as those not intersecting the *nic* site.

To prevent data leakage between the training and evaluation phases, the IMG/PR dataset was partitioned at the plasmid sequence level, allocating 75% of plasmids to the training set, 5% to the validation set, and 20% to the test set. Although we isolated task-specific subsets while designing and evaluating the pipeline, we maintained strict isolation across the primary partitions throughout all downstream work.

Evaluating PRIoriT was constrained by incomplete ground-truth annotations of *oriT* sites available through existing tools, which potentially caused correct predictions of uncharacterized *oriT*s to be mislabeled as false positives, artificially penalizing reported precision metrics. To address this, we constructed a high-confidence test set by retaining only plasmids with a single detectable *oriT* containing a known *nic* site. While plasmids harboring multiple *oriT*s remain a potential source of noise, this filtering process offers a more reliable assessment of the model’s predictive accuracy. The resulting test set contained 929 plasmid sequences and served as the standard benchmark across both the baseline and OOD evaluations.

### Feature extraction

For each window, we extracted 2,477 features across four main categories: local genomic context, secondary structure, physicochemical properties, and global plasmid characteristics, as detailed below.

#### Local genomic context

Genomic context for each window was assembled from the perspective of both distance and strand-relative relation by extracting the 30 closest neighboring genes, the closest upstream and downstream genes on both the examined and opposite strands (which may overlap with the closest 30 genes), and the nearest relaxase. For each collected gene, we recorded its annotated product (or HMM profile when available), the KEGG Orthology (KO) (Kanehisa and Goto 2000), and membership in functional categories of interest (namely, defense, anti-defenses, biofilm, leading region enriched families, and conjugative functions such as the T4CP and T4SS ATPase). Specifically, for relaxase genes, we also annotated their mobility group based on a curated set of relaxase HMM profiles. Finally, we computed several aggregating features, including gene count per functional category, gene distribution across strands, and the longest consecutive run of co-directional genes.

#### Secondary structure

Secondary structure was predicted for each 200 nt window using ViennaRNA (v2.7.0) (Lorenz et al. 2011) with a DNA parameter set (DNA_Mathews1999). In addition to the secondary structure, minimum free energy was also retrieved as a feature for our model. The dot-bracket structure was parsed into discrete structural motifs (e.g., stems, bulges, and loops) using forgi (v.2.2.3) (Thiel et al. 2019). From these motifs, we engineered structural features including the total loop count, maximum stem length, aggregated stem length within the window, and key hairpin characteristics.

#### Physicochemical properties

Computational representations of DNA physicochemical properties were derived using repDNA (B. Liu et al. 2015). Specifically, we extracted two feature sets from the library: dinucleotide auto-covariance (DAC) and pseudo k-tuple nucleotide composition (PseKNC). For each window, the features were calculated at three levels of granularity: (i) the entire 200 nt sequence, (ii) the central 100 nt, and (iii) an asymmetric 40 nt region surrounding the center point (30 nt upstream and 10 nt downstream). Guided by previously reported structural motifs near the *oriT* (Zrimec and Lapanje 2018), we designed the latter two localized sub-windows to maximize signal when the *nic* site is at the center of the window.

We implemented an optimized version of the repDNA library to overcome performance limitations in the original library. We validated our implementation on a random subset (5% of the training dataset), confirming exact numerical parity with the original package. The optimized codebase was made available with this study.

#### Global plasmid characteristics

In addition to window-specific features, we curated global plasmid-level features that remained invariant across all windows within a given plasmid. These included sequence length, gene count, GC content, DNA Shannon entropy, per-strand percentage of coding nucleotides, and flags indicating the presence of relaxase and T4SS genes.

### Designing PRIoriT first phase machine-learning pipeline

Designing the first phase of the PRIoriT model included five sequential stages: (i) sampling strategy, (ii) model classifier selection, (iii) feature engineering, (iv) hyperparameter optimization, and (v) feature selection. Methodological decisions at each stage were tuned and evaluated on the independent validation set (5% of our dataset). Across all stages, we selected the configuration that maximized average precision (AP) on the validation set, unless explicitly stated otherwise.

#### Sampling strategy

Across the entire IMG/PR database, our approach generated 286,932,344 samples (200 nt subsequences), a scale that exceeded the memory capacity and training stability of the offline learning classifier we considered in this study. Designing an effective down-sampling strategy was therefore necessary and critically influenced downstream model generalization performance. We considered two sampling approaches that differ in sampling granularity. First, plasmid-level sampling, which retained all window loci across selected plasmids, while varying the ratio of *oriT-*harboring to *oriT*-lacking sequences. Second, locus-level sampling, which sparsely sampled windows across a broad range of plasmids. To address the inherent class imbalance, we also evaluated whether including all known *oriT* loci outperformed strictly proportional sampling.

A hybrid mixed-granularity strategy yielded the highest validation performance. The chosen approach produced a training set of 2,117,399 windows (∼0.74% of the original dataset), comprising 800 full plasmids (600 of which with *oriT* sites), 800,000 randomly sampled windows across the database, and the complete set of all available annotated *oriT* loci.

#### Model selection

We evaluated multiple machine learning classifiers, including Random Forest (Pedregosa et al. 2011), two variations of Balanced Random Forest (Lemaître et al. 2017), XGBoost (Chen and Guestrin 2016), LightGBM (Ke et al. 2017), Easy Ensemble, Logistic Regression, and Multi-Layer Perceptron (MLP). To account for varying learning biases and feature requirements, we lightly tuned model hyperparameters and one-hot encoded categorical features for linear and neural architectures. Easy Ensemble and MLP were discarded because, in addition to inferior performance on a preliminary smaller dataset, they failed to scale to the larger training set. Notably, while LightGBM achieved the highest AP on the validation set, it was highly sensitive to hyperparameter tuning, with its default configuration performing poorly.

#### Feature processing

We standardized continuous numerical features, such as plasmid length and gene counters. Additionally, we one-hot encoded low-cardinality categorical features, including the relaxase mobility group and the relative gene positions (upstream, downstream, sense vs antisense). Furthermore, we converted high-cardinality categorical product annotations and KO terms into numerical feature representations (embeddings) by training a separate word2vec model (Mikolov et al. 2013) for each. The models were trained with an embedding dimension of 16 and a context window size of 2 on either side (5 genes in total), with a dedicated token for unlabeled genes. To assemble the training set for the word2vec model, we treated the closest 30 genes for each window in each of the training plasmids as a “sentence”.

#### Hyperparameter optimization

Given the observed sensitivity of the selected LightGBM architecture to hyperparameter selection, we conducted rigorous hyperparameter optimization using the Optuna framework (Akiba et al. 2019), which automates the search in the hyperparameter space. We ran 100 trials, aimed at optimizing the F1 metric across a vast parameter search space. The final model incorporated the optimal configuration identified during optimization (n_estimators=200; learning_rate=0.19416; num_leaves=265; max_depth=11; min_child_samples=50; colsample_bytree=0.564672; class_weight=“balanced”; is_unbalanced=False).

#### Feature selection

Feature selection was evaluated as the final step of the pipeline using recursive feature elimination optimized for average precision. Despite the high feature dimensionality and the fact that several features are highly correlated, the process did not significantly improve the classifier performance on the validation set. We therefore trained the final model using the entire feature set, relying on the LightGBM’s ability to perform implicit feature selection during tree construction.

### Implementing non-maximum suppression

We designed the second phase of PRIoriT to address the dependency between adjacent windows introduced by the sliding-window approach we used to analyze the plasmid sequence. Because adjacent overlapping windows share sequence context, *oriT* regions produce clusters of redundant, highly scored predictions rather than discrete points. Furthermore, applying a fixed classification threshold to these continuous peaks would inherently tend to mislabel windows at the boundaries of the *oriT* element as either false negatives or false positives, distorting evaluation metrics and misrepresenting true detection capability. To resolve this, we adapted the Non-Maximum Suppression (NMS) algorithm (Neubeck and Van Gool 2006), a technique widely used in computer vision, which solves a similar problem of filtering overlapping bounding-box detections into a single representative candidate.

The second PRIoriT phase, which implements NMS, contains three distinct operations. First, the raw window scores are smoothed using a moving average of size five across adjacent windows (two upstream and two downstream). Second, we identified and isolated windows with local-maxima scores above a defined threshold (see below), excluding neighboring windows. Finally, we employed a greedy approach, iterating over detections in descending score order, suppressing any lower-scoring detections within a 2 kb span across both strands. Notably, this methodology effectively means only one *oriT* at most could be detected within this 2kb span on either strand.

The combination of dependencies between adjacent overlapping windows and score smoothing conducted during the second NMS phase resulted in a skewed score that does not optimize classification at a threshold of 0.5. Therefore, we recalibrated the positive classification threshold to maximize the F1 score. To this end, we curated a high-confidence dataset of 1,000 plasmids from the training partition and performed a plasmid-level cross-validation evaluation. We identified the threshold that maximized F1 for each fold and then averaged the thresholds across folds. This methodology yielded a threshold of 0.35 for our baseline scenario, which we used for PRIoriT annotation mode.

### Performance metrics and evaluation criteria

Identifying *oriT* is a problem with inherent extreme class imbalance, where standard accuracy is artificially inflated by the dominant negative class. To account for this, performance evaluation and pipeline optimization were guided by metrics geared toward detection of positive instances. Specifically, we prioritized Average Precision (AP), F1, and Precision-Recall curves.

The criteria for correct *oriT* identification heavily influence performance evaluation. We adopted two definitions of a true positive to capture different characteristics of the *oriT*. First, a relaxed definition focused on finding the spatial proximity of the *oriT* site classifies any 200 nt sequence that intersects the *nic* coordinates, regardless of strand, as a correct prediction. Second, to reliably identify directionality and detect the leading region entering a recipient bacterium, a stricter definition further restricts true positives to the same strand as the *nic* site.

### Out-of-distribution (OOD) evaluation through leave-one-group-out

For out-of-distribution (OOD) evaluation, we employed a leave-one-group-out methodology, iteratively excluding the target group from the training set while retaining it in the test set. As OOD detection further shifts reported scores, we recalibrated a threshold for each set of scenarios using the same methodology on the training partition. The resulting thresholds are 0.15 for *oriT* family generalization, 0.1 for mobility group generalization, and 0.05 for bacterial host generalization. We adopted the 0.15 threshold for the expansion mode and 0.05 for the exploration mode based on the evaluation results of these scenarios.

#### oriT OOD scenarios

To evaluate the model’s capability to generalize to novel *oriT* families, we clustered all *oriT* query sequences using MMseqs2 (version=v18.8cc5c; task=easy-cluster; min-seq-id=0.2; coverage=0.2) (Steinegger and Söding 2017). We then assigned each *oriT* in our positive set to the cluster of the *oriT* query that detected it. We selected the five largest clusters in the test set identified by queries from oriTDB (G. Liu et al. 2025) and named each after a prominent, well-known *oriT* within the cluster (ColE1, R751, RK2, pMV158, pSC101).

#### Mobility group OOD scenarios

We assigned mobility groups to plasmids based on relaxase annotations derived from our curated set of HMM profiles. Plasmids encoding multiple relaxases were assigned to all relevant mobility groups. Under our leave-one-group-out design, we excluded such multi-relaxase plasmids from training whenever any associated mobility group was held out, but kept them in the test set for all corresponding evaluation scenarios. To ensure reliable performance estimates, we restricted our scenarios to mobility groups possessing at least 20 plasmids in the test set.

#### Bacterial host OOD scenarios

Bacterial host annotations for plasmids in our dataset were sourced from IMG/PR metadata. Specifically, we used the bacterial host order to stratify our sets. To prevent leakage due to missing host annotations, we excluded any plasmid with unknown host taxonomy from our training sets for these OOD scenarios, substantially reducing the effective training size.

#### Macro-averaging scenarios metrics

To demonstrate the aggregate effect of each OOD category, we constructed a macro-averaged performance curve across all corresponding scenarios. Specifically, we resampled each scenario’s curve onto a shared 200-point grid and calculated an unweighted average at each grid coordinate across all scenarios within the group. Because each scenario is weighted equally, this methodology gives more weight to individual plasmids from underrepresented groups.

### Evaluating performance on the external plasmid dataset

To benchmark model generalization on experimentally validated targets, we curated an external evaluation set comprising 31 oriT sites across 30 complete plasmids. For reliable assessment, we extracted all *oriT* records from oriTDB with an experimentally verified *nic* site; then queried NCBI for the plasmids harboring these sites, and retained only sequences explicitly annotated as complete. We relied on our clustering of *oriT* queries to exclude any similar positive samples from our training dataset. To avoid omitting all training matches simultaneously, we partitioned the 30 plasmids into four distinct subsets. We then evaluated each subset independently, each iteration excluding only training samples homologous to the 25% of the test subset actively under evaluation.

### Conducting the benchmark with oriTfinder

To assemble the oriTfinder benchmark dataset, we obtained the RefSeq accession numbers from the original oriTfinder paper (X. Li et al. 2018), and downloaded the complete nucleotide sequences via NCBI Entrez. We used the same metrics reported by oriTfinder to facilitate direct comparability, including sensitivity (Sn), specificity (Sp), and positive predictive value (PPV).

### Evaluating performance against newly discovered *oriT* sites

We assembled a set of recently discovered *oriT* queries from Ares-Arroyo et al. (2024). Of the 21 families reported by Ares-Arroyo et al., we selected five that featured both experimental evidence and predicted *nic* sites. We searched for homologous *oriT* sites in our dataset using a blastn search (version=v2.17.0+; task=’blastn-short’; e-value=1e-04; dust=no). Importantly, to evaluate the model’s ability to discover these *oriT* families *de novo*, we did not use matching loci in the training data for this assessment. Consistent with our internal evaluations, we restricted the final benchmark set to plasmids that were identified with exactly one *oriT* site, yielding a final test set of 75 plasmid sequences.

### Filtering relaxase candidate families

To identify putative relaxase families, we first generated candidate unannotated families by clustering predicted ORFs with CD-HIT (W. Li and Godzik 2006) at 70% sequence identity (version=4.8.1; -aS 0.5; -c 0.7; -n 5). For this analysis, only clusters with at least five members were retained if at least 90% of their members had no known annotation. We then filtered out clusters in which at least one of their members was identified by CONJScan and kept clusters with an average ORF length between 1,000 and 3,500 bp, which align with the typical length of canonical relaxases. Finally, we applied a genomic context filter, preserving only clusters in which at least 30% of the members were located in plasmids with a predicted *oriT*, and of those, at least 50% reside up to 5 genes from the predicted *oriT* site.

### Analyzing relaxase candidates

To evaluate candidate clusters, we performed structural homology searches using a representative sequence from each cluster. The protein three-dimensional structures were predicted using ESMFold (v2.0.1) (Z. Lin et al. 2023) and searched in the Swiss-Prot (Bairoch 1996) database using Foldseek (v10.941cd33; easy-search mode) (van Kempen et al. 2024). The final pool of candidate families was compiled by matching to a set of 12 hand-curated relaxases from the Swiss-Prot database, retaining candidates with an E-value of 1e-04 or better. Conserved structural domains within candidate relaxases were annotated if the Foldseek alignment spanned at least 50% of the reference domain’s length.

To construct a phylogenetic tree of the candidate relaxases, we combined all novel predictions with known HUH-domain relaxases (MOB_F_, MOB_Q_, MOB_P_, MOB_V_) identified in the IMG/PR database. As the mobility group is defined by the relaxase domain alone (Garcillán-Barcia et al. 2009), we restricted each candidate to this domain based on its Foldseek alignment to the hand-curated relaxases. We further adjusted domain boundaries by up to 30 residues to account for family-specific differences by covering confidently predicted regions of the ESMFold structure (pLDDT ≥70). We then deduplicated these relaxases using CD-HIT (W. Li and Godzik 2006) at a 90% sequence identity and 80% coverage threshold, and subsequently subsampled 800 known relaxases. Multiple sequence alignments (MSA) were then generated using MAFFT (v7.526) (Katoh et al. 2002) with L-INS-i, and maximum-likelihood inference was used to generate the phylogenetic tree using IQ-TREE (v3.1.2) (Wong et al. 2026), model selection restricted to LG, WAG, and JTT; 1,000 ultrafast bootstrap replicates; NNI optimization. For selected candidate families, we visualized a three-dimensional structural alignment using NGL Viewer (Rose et al. 2018), integrated within the Foldseek web server.

## Data availability

The profiles (pHMMs) generated in this study, as well as the model itself, are available via Zenodo at https://doi.org/10.5281/zenodo.25012891. The sequences used to train the model are available via IMG/PR at https://genome.jgi.doe.gov/portal/IMG_PR.

## Code availability

The source code for PRIoriT, including the optimized repDNA implementation, is available on GitHub at https://github.com/burstein-lab/PRIoriT, and the PRIoriT model itself is archived via Zenodo at https://doi.org/10.5281/zenodo.25012891.

## Acknowledgments

We wish to thank Karin Mittelman, Chen Agassy, and Ella Rannon for their valuable feedback during the research and critical reading of the manuscript, and Dr. Bruria Samuel for insightful discussions that inspired this work.

## Author Contribution

O.B. and D.B. conceived the study and compiled the data. O.B. and D.B. designed the analysis. O.B. performed the model construction and all the analyses. O.B. and D.B. wrote the manuscript.

