## Supplementary Tables for "PRIoriT: Revealing the Origins of Transfer Across the Prokaryotic Tree of Life": PRIoriT - Supplementary Tables.docx

^2^Correspondence: [davidbur@tauex.tau.ac.il](mailto:davidbur@tauex.tau.ac.il)

**Table S1. PRIoriT *oriT* predictions on IMG/PR.** Provided in S1_imgpr_predictions.csv. Each row represents a single *oriT* prediction with a score of at least 0.05. In total, 97,037 *oriT*s were predicted over 81,1799 of the IMG/PR plasmids.

**Table S2. PRIoriT model features.** Provided in sheet S2_model_features of supplementary_tables.xlsx. Represents the 1,538 features of PRIoriT before preprocessing, with each row specifying the feature name, category, and preprocessing steps applied. The table includes the physicochemical features (1,056), genomic-context features (463), secondary structure (11) and plasmid-wide features (8). Embedding for the genomic context features created by the preprocessor expands the feature set from the 1,538 features in the table to the 2,477 specified in the paper.

**Table S3. Novel relaxase families.** Provided in sheet S3_novel_relaxase_families of supplementary_tables.xlsx. Each row in the table describes one of the 54 relaxase families shown in Figure 7. The table includes 48 candidate novel relaxases, and an additional 6 families which were dropped from the analysis either because the structural alignment did not align with the relaxase domain, or distant members of the family were identified by CONJScan.
